# Functional overlap and specialization of two related tomato Aux/IAAs

**DOI:** 10.64898/2026.12.29.777262

**Authors:** Neta Gershon, Naama Teboul, Alon Israeli, Nave Man, Naomi Ori

## Abstract

In flowering plants, Aux/IAA proteins, which are repressors of auxin response, belong to gene families with multiple members. Much of the current knowledge about their function comes from gain-of-function mutations and gene silencing, and information about the functions of individual Aux/IAAs is scarce. Here, to investigate the individual and shared developmental roles of specific tomato Aux/IAAs, we generated *Sliaa27* mutants and characterized the developmental effect of mutant combinations with gradually decreasing doses of the closely related *E/SlIAA9* and *SlIAA27* genes. We found both specialized and overlapping roles for these genes in plant architecture, compound-leaf, flower and fruit development. Each single mutant served as a sensitized background to identify novel functions of the other gene, which together exposed novel roles in pistil and fruit development. The double mutants had elaborated stigma and altered style development, and stabilized parthenocarpic fruit development. Fruits were gradually elongated with reduced gene dose, which resulted from both altered ovary shape and flower-organ fusion that constrained radial growth. Together, the results reveal developmental-context specific roles of *Aux/IAA* genes and emphasize the importance of functional characterization of Aux/IAA genes in an array of species.

**Highlight:** Flowering plants have multiple Aux/IAA auxin-response repressors. In this work, mutant combinations of two tomato Aux/IAA genes expose shared and unique roles in balancing developmental flexibility and robustness.

## Introduction

Aux/IAA proteins are central components of transcriptional auxin signal transduction. They repress transcription of auxin-responsive genes by binding to transcription factors from the Auxin Response Factor (ARF) family and inhibiting their activity. Under elevated auxin levels, auxin binds to the TIR1/AFB receptors, which increases the affinity of the Aux/IAA repressors to the receptors, leading to Aux/IAA degradation via the 26S proteasome and releasing ARFs to activate transcription (Tiwari *et al*., 2001; Lavy and Estelle, 2016; Weijers and Wagner, 2016; Leyser, 2018; Chu *et al*., 2026). Canonical Aux/IAA proteins contain four conserved regions; domain I is the transcriptional repression domain, domain II (or degron) is responsible for auxin-mediated Aux/IAA degradation, and domains III and IV together form the C-terminal Phox and Bem1 (PB1) domain, which mediates protein-protein interactions with ARF proteins and other Aux/IAA proteins (Gray *et al*., 2001; Tiwari *et al*., 2004; Korasick *et al*., 2014; Nanao *et al*., 2014; Morffy and Strader, 2022). Mutations in the degron stabilize the otherwise short-lived Aux/IAA proteins and cause an array of gain-of-function molecular and developmental phenotypes (Rouse *et al*., 1998; Nagpal *et al*., 2000; Hamann *et al*., 2002; Galli *et al*., 2015). Mutations in the PB1 domain impair protein-protein interactions and, as a consequence, disrupt the repressive activity of Aux/IAA proteins (Rouse *et al*., 1998; Ouellet *et al*., 2001; Korasick *et al*., 2014; Ni *et al*., 2014). While in basal plant lineages there are one or a few Aux/IAA genes (Flores-Sandoval *et al*., 2015; Lavy *et al*., 2016), in flowering plants the family has expanded to include multiple members (Su *et al*., 2023; Wen *et al*., 2025). For example, Arabidopsis has 29 Aux/IAA genes and tomato 25-26 (Liscum and Reed, 2002; Audran-Delalande *et al*., 2012; Wu *et al*., 2012). This raises the question of the biological role of the expansion of this gene family, along with a similar expansion of the ARF family and a more modest expansion of the TIR/AFB family (Hernández-García *et al*., 2024). Yet the expansion also complicates the investigation of this question and the elucidation of the developmental roles of specific Aux/IAAs, due to functional overlap.

Much of the knowledge on the developmental functions of Arabidopsis Aux/IAA comes from gain-of-function mutations in the degron domain that stabilize the proteins, or from transgenic overexpression of such stabilized proteins. These mutations showed both similar and distinct phenotypes (Liscum and Reed, 2002). For example, several gain-of-function mutants had short hypocotyl and reduction of the number of lateral roots, while the *bdl/iaa12* mutant uniquely led to lack of embryonic roots (Hamann *et al*., 1999, 2002; Liscum and Reed, 2002; Wen *et al*., 2025). These studies were very informative in elucidating the general roles of Aux/IAAs, but without complementation by loss-of-function analysis, these may at least partially miss the unique roles of specific Aux/IAAs (Liscum and Reed, 2002; Israeli *et al*., 2020). Loss-of-function mutants in Arabidopsis Aux/IAA resulted mostly in weak or lack of phenotypic alterations, probably due to functional overlap (Nagpal *et al*., 2000; Reed, 2001; Liscum and Reed, 2002; Overvoorde *et al*., 2005; Ori, 2019; Israeli *et al*., 2020). *shy2/iaa3* loss-of-function Arabidopsis mutants revealed a role of SHY2 in root elongation, lateral root formation, gravitropism and the determination of root-meristem size (Tian and Reed, 1999; Dello Ioio R *et al*., 2008), and a sextuple mutant in IAA3 and related genes caused a shade-avoidance-like phenotype (Yang *et al*., 2024). Assessment of *aux/iaa* mutants under stress conditions expanded the knowledge of their unique roles (Shani *et al*., 2017; Salehin *et al*., 2019; Kumar *et al*., 2026). Understanding how the expansion of the Aux/IAA family enabled the combination of robustness by functional overlap alongside the evolution of specific developmental roles, will require the characterization of single and multiple *aux/iaa* loss-of-function mutants. Furthermore, broad understanding of Aux/IAA function will require the characterization of *aux/iaa* mutants in multiple species.

Unlike Arabidopsis, reduction of the expression of individual Aux/IAA genes in other species led to obvious phenotypic alterations. In strawberry, RNAi-based suppression of *FaIAA27* resulted in increased and early anthocyanin accumulation, which is opposite to the phenotype caused by suppression of FaARF9, pointing to a developmental role of a specific Aux/IAA-ARF pair (Zhao *et al*., 2026). Antisense-based suppression of potato *StIAA2* led to tall plants with curved leaf primordia and hyponastic petioles (Kloosterman *et al*., 2006). Mutations in the tobacco NtIAA17 led to increased sensitivity to salt stress (He *et al*., 2026). In tomato, suppression of different SlAux/IAA genes led to multiple developmental and hormone-related phenotypes, with some processes affected commonly by multiple Aux/IAA, and others with a unique role for a specific Aux/IAA. Suppression of *SlIAA3* resulted in altered apical dominance, reduced auxin sensitivity, exaggerated apical hook curvature in the dark and reduced petiole epinasty (Chaabouni *et al*., 2009). Plants with reduced expression of *SlIAA15* had reduced apical dominance, altered development of axillary shoots, dark green leaves with large cells and a substantial reduction of trichome numbers (Deng *et al*., 2012).

One of the most characterized tomato SlAux/IAA gene is *ENTIRE* (*E*)/*SlIAA9*. Suppression of its activity led to an array of vegetative and reproductive phenotypes, some of which are common with suppression of other Aux/IAAs and some unique to *E* (Wang *et al*., 2005, 2009). The classic tomato mutant *entire* (*e*) was subsequently identified as caused by a mutation in this gene (Zhang *et al*., 2007; Berger *et al*., 2009; Koenig *et al*., 2009). The most characteristic phenotypes of *E* suppression or loss-of-function were simplified leaves and altered fruit development, including the production of parthenocarpic fruit in some combinations of genetic background, growth conditions and mutant allele (Wang *et al*., 2005; Zhang *et al*., 2007; Saito *et al*., 2011; Mazzucato *et al*., 2015; Abe-Hara *et al*., 2021). Subsequently, *e* loss-of-function mutants were generated in an array of tomato cultivars and shown to result in various degrees of fertilization-independent fruit set (Ueta *et al*., 2017; Nguyen *et al*., 2024). Due to the clear phenotypes of *e* mutants and their variable penetrance, they can be utilized as a sensitized background to uncover additional players that are involved in these developmental processes, including other, closely related Aux/IAAs. Furthermore, mutant combinations with closely related Aux/IAAs may uncover additional roles that were not revealed by the single mutants. *SlIAA27* is the closest homolog of *E*. RNAi-based suppression of *SlIAA27* resulted in pleiotropic phenotypes including reduced auxin response, elongated roots, reduced pollen and ovule fertility, altered fruit shape, seedless fruits and reduced chlorophyll level (Bassa *et al*., 2012). Further analysis of *SlIAA27* RNAi plants revealed an effect on strigolactone-biosynthesis genes and the related colonization of mycorrhizal fungi. The gene was shown to be affected by both auxin and ethylene and to affect auxin- and ethylene-related processes (Guillotin *et al*., 2017; Liu *et al*., 2018). These studies substantially advanced the understanding of the natural roles of specific Solanaceae Aux/IAAs. However, phenotypes resulting from gene suppression may still suffer from lack of specificity and from a partial elucidation of the roles of a specific gene. Therefore, loss-of-function or hypomorphic mutations in specific Aux/IAAs, as well as higher-order mutant combinations, should be very informative in elucidating the endogenous unique and overlapping roles of specific tomato Aux/IAAs.

Here, to address the unique and overlapping developmental roles of *E* and *SlIAA27*, we generated mutations in *SlIAA27*, and characterized a genotypic range of plants with gradually reduced *E* and *SlIAA27* doses. We show that *E* and *SlIAA27* have both overlapping and unique roles. Reducing the *SlIAA27* dose enhanced the well-characterized *e* mutant phenotypes, with extremely simplified leaves and increased penetrance of the parthenocarpic-fruit phenotype. The *e Sliaa27* double mutants also exposed previously unknown roles of these genes, with the double mutants having elongated fruits, fused organs, bushy plant architecture, short and wide style and enlarged stigma. These results contribute to the understanding of the developmental relevance of the expanded Aux/IAA family and provide insights as to the specific and common developmental roles of a subset of tomato Aux/IAAs.

## Materials and Methods

### Plant material and growth conditions

Tomato (*Solanum lycopersicum*) cv. M82 (LA3475) was the genetic background used for the study. Seeds were germinated and grown in a controlled room or chamber for 2–4 weeks. Seedlings were transferred to a greenhouse under daylight and mild heating in winter, or to a net house with no temperature control in summer. The *e (e4-e3335)* and *DR5:VENUS* genotypes were described previously (Berger *et al*., 2009; Shani *et al*., 2010). The *Sliaa27-1* and *Sliaa27-2* mutants were generated during this study. *SlIAA9/E*-Solyc04g076850. *SlIAA27*-Solyc03g120500.

### Phylogenetic analysis

Amino acid sequences of tomato Aux/IAA proteins were retrieved from the Sol Genomics Network (SGN) based on the ITAG4.0 annotation and aligned using MUSCLE in MEGA11 (Tamura *et al*., 2021). Phylogenetic analyses were performed using the maximum-likelihood method with the JTT model and gamma-distributed rate variation among sites, and 1,000 bootstrap replicates. The phylogenetic tree included 24 annotated tomato Aux/IAA proteins. SlIAA21, previously reported, was not included as it was absent from the ITAG4.0 annotation.

### Gene expression analysis

Publicly available RNA-seq expression data for *E* and *SlIAA27* across different tomato tissues and developmental stages were taken from the EMNL-EBI Expression Atlas (Madrigal *et al*., 2026) at https://www.ebi.ac.uk/gxa/home. The original expression dataset (accession number E-MTAB-4812) was obtained from a previously published study (Sato *et al*., 2012). Expression values, reported as transcripts per million (TPM), were log_2_(TPM+1) transformed and visualized as a heatmap using GraphPad Prism.

### CRISPR/Cas9 construct design

A construct targeting the *SlIAA27* gene was designed to generate deletions within the PB1 domain, using two sgRNAs designed by the CRISPR-P server (http://cbi.hzau.edu.cn/crispr). sgRNAs were assembled by the Golden Gate method (Weber *et al*., 2011).

### Plant transformation and tissue culture

Genetic transformation of tomato was performed using an *Agrobacterium* - mediated cotyledon transformation protocol adapted from (McCormick, 1991). Binary vectors were delivered into *Agrobacterium tumefaciens* GB3101 by electroporation. Cotyledon explants were obtained from 7-10 day-old M82 seedlings grown in sterile conditions on Nitsch medium. Prior to transformation, the explants were incubated in the presence of acetosyringone for 24 h under dark conditions. Co-cultivation with *Agrobacterium* (OD=0.35-0.4) was carried out for 48 h in the dark in the presence of acetosyringone. Shoot regeneration and root induction were achieved by sequential transfer of the cotyledon onto J1, J2, J3, and rooting media, following previously described protocols (Israeli *et al*., 2019, 2023). Regenerated plants (T_0_) were established in soil under protected conditions.

The presence of the transgene in T_0_ plants was verified by PCR, with primers Flag_F and Cas9_R, detailed in Supplementary Table 1. Mutations were identified by sequencing PCR-amplified fragments containing the targeted genomic regions. Plants carrying the desired mutation were self-pollinated or crossed with M82 to obtain stable mutant lines. In *Sliaa27-1*, the transgene was segregated out from F_2_ progeny of the cross to M82.

### Imaging, quantification and measurements

Leaf phenotyping and imaging were conducted on 5^th^ leaves. Leaves and fruits were photographed using a Nikon D5200 camera. Leaflets were classified and quantified as primary, secondary, or intercalary according to their position and order as previously described (Ben-Gera *et al*., 2016). Fruit length and width were measured on red fruits using a caliper, and fruit-shape and ovary-shape indices were calculated by dividing length by width.

Pistil imaging and style and stigma measurements were conducted at anthesis using a Nikon SMZ1270 stereomicroscope with a DS-Ri2 camera and NIS-Elements software. Fresh stigmas were imaged at anthesis using a scanning electron microscope (Phenom ProX; Phenom-World, Eindhoven, the Netherlands), without prior fixation, dehydration, or conductive coating. Images of ovary cross-sections (also at anthesis) were captured using a Leica DM500 light microscope with a 4X objective and an integrated digital camera (Leica ICC50 W). Internode length was measured on the first 5 main-stem internodes, between the first and the sixth true-leaf-nodes. Axillary-branch length, the number of axillary shoots longer than 1 cm and the number of expanded leaves on axillary shoots were measured on axillary shoots from the first six true-leaf nodes.

### Emasculation experiments

Flowers were emasculated by removing the sepals, petals, and stamens. Emasculation was conducted 1 day before anthesis for the fruit-set experiments (Figure 6), and 1-2 days before anthesis for the analysis of the effect of mechanical restriction of fruit shape (Figure 5). The percentage of fruit set was calculated as the percentage of emasculated flowers that developed into red fruits, and fruit measurements were conducted on ripe red fruits. The absence of seeds was verified in the resulting fruits.

### Histological analysis of ovaries

Ovaries were collected at anthesis and immediately immersed in FAA fixative containing 10% (v/v) formaldehyde, 5% (v/v) acetic acid, and 50% (v/v) ethanol in distilled water. Samples were subjected to vacuum infiltration for 30 min and incubated overnight at 4°C. Fixed tissues were dehydrated through a graded ethanol series, followed by progressive replacement of ethanol with K-Clear (Kaltek srl, Saonara, Italy). Following clearing in 100% K-Clear, samples were infiltrated with paraffin (Paraplast Plus, Leica Biosystems) and embedded in paraffin molds. Longitudinal sections (8 µm thick) were placed on microscope slides, deparaffinized in K-Clear, rehydrated, and stained with 0.5% (w/v) toluidine blue for 30 s to visualize ovary tissue organization. Following washing, dehydration, and clearing, sections were mounted in Entellan (Merck, Darmstadt, Germany) and examined using light microscopy.

### RNA extraction and qRT-PCR analysis

For RNA extraction, each biological replicate consisted of a pool of 5-6 shoot apices (including the shoot apical meristem (SAM) and the three youngest leaf primordia, P1-P3), 5-6 1.5 mm flower buds, or 5-6 pistils.

Total RNA was isolated using the RibospinTM Plant Kit (GeneAll), including a DNase treatment step. cDNA synthesis was performed using either the UltraScript cDNA Synthesis Kit (PCR Biosystems, London, UK) or SuperScript II reverse transcriptase (Invitrogen), with 0.1, 0.4 or 1 µg of total RNA, respectively. Quantitative real-time PCR (qRT-PCR) was carried out using SYBR premix on a Corbett Rotor-Gene 6000 real-time PCR system. Relative gene expression levels were determined using standard curves and normalized to the EXPRESSED (EXP) reference gene (Expósito-Rodríguez *et al*., 2008). All primer sequences used in this study are listed in Supplementary Table S1.

### Statistical analysis

All graphs were generated using GraphPad Prism (v11.0.0 for Windows; GraphPad Software, Boston, MA, USA; https://www.graphpad.com/). Statistical analysis was performed using GraphPad Prism, except for qRT-PCR data, which were analyzed using a two-tailed Student’s *t*-test, equal variances, in Microsoft Excel. Differences among genotypes were analyzed using ordinary one-way ANOVA, followed by Tukey’s multiple comparison test when the assumption of homogeneity of variance was met. When equal variance could not be assumed, Welch’s ANOVA followed by Dunnett’s T3 multiple comparison test was used, following GraphPad Prism recommendations. For leaflet-number analysis, in which certain genotypes showed no variation and Welch’s ANOVA could not be performed in GraphPad Prism, we used a one-way ANOVA followed by Tukey’s multiple comparison test, given the comparable sample sizes among genotypes, which mitigates the effects of unequal variances. Statistical significance was defined as *P*<0.05. Sample size and statistical tests used for individual experiments are specified in the corresponding figure legends.

## Results

### Partial functional overlap between *E* and *SlIAA27* in compound-leaf development

To examine the specific roles of E and its closest homolog, SlIAA27, we generated mutants in the *SlIAA27* gene and characterized single and double mutants in these genes (Fig. 1A, B). Both genes had the canonical Aux/IAA domain structure. Examination of publicly available RNA-seq data showed that *E* and *SlIAA27* are both expressed in multiple tissues, but that their expression profiles are partially distinct. *E* had relatively high expression in leaf, flower, and fruit tissues. *SlIAA27* was broadly but weakly expressed in many tissues, and relatively higher expression was detected mainly in fruits (Fig. 1C). Among tomato Aux/IAA family members, *E* and *SlIAA27* exhibited the highest mean expression in ovary and fruit tissues (Pattison *et al*., 2015).

**Fig. 1:**
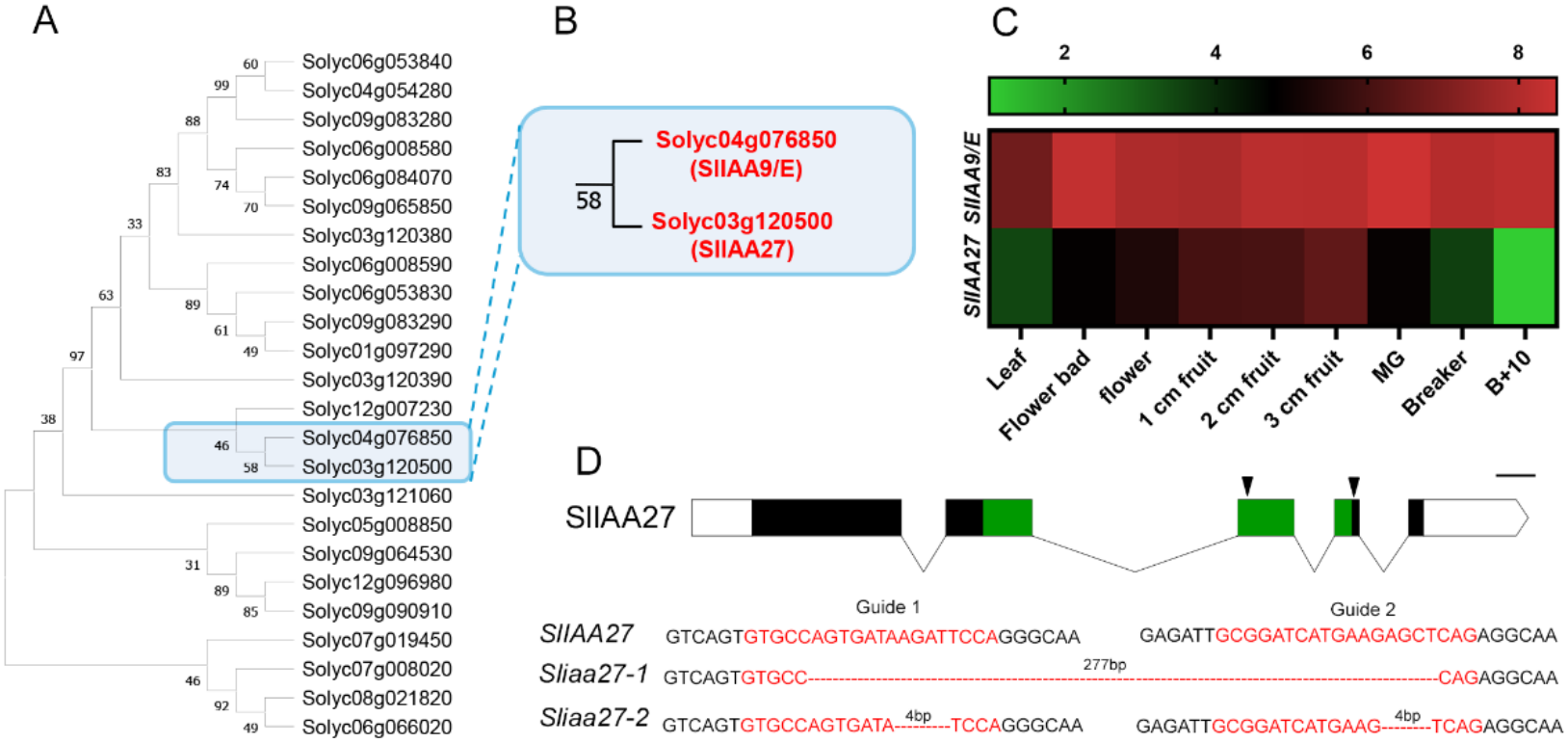
*SlIAA27* is the closest homolog of *E*. (A) Phylogenetic relationships among tomato Aux/IAA proteins, highlighting the clade containing SlIAA9/E and SlIAA27. (B) Enlarged view of the clade containing E and SlIAA27. (C) Heatmap showing the expression patterns of *E* and *SlIAA27* across tomato tissues and developmental stages. Expression data was obtained from the EMBL-EBI Expression Atlas (https://www.ebi.ac.uk/gxa/home) (Madrigal *et al*., 2026) and presented as log_2_(TPM+1) transformed and Z-score normalized independently for each gene across tissues. Abbreviations: MG, mature green fruits; B+10; fruits 10 days after the breaker stage. (D). Top: Schematic structure of the *SlIAA27* gene. Exons and introns are represented by boxes and connecting lines, respectively. The region encoding the PB1 domain is indicated in green. The locations of the sgRNAs used to generate the mutants are indicated by black arrowheads. Bottom: sequences of the sgRNAs used for generation of mutants (in red) and the deletions in the two mutant alleles, indicated by red dots.

Two mutant *Sliaa27* alleles were generated, both with lesions in the PB1 domain, a conserved domain involved in Aux/IAA protein interactions (Fig. 1D). The *Sliaa27-1* allele has a 277-bp deletion encompassing most of the third and fourth exons, and therefore lacks most of the PB1 domain. The *Sliaa27-2* allele has a four-bp deletion in the third exon and a four-bp deletion in the fourth exon, inside and adjacent to the conserved domain, respectively. *SlIAA27* expression was slightly elevated in *Sliaa27-1* mutants (Supplementary Fig. S1A, B), in accordance with the nature of the lesion and possibly indicating feedback regulation. *E* expression was not altered in the *Sliaa27-1* mutants, and was reduced to a similar extent in *e* and *e Sliaa27-1* mutants (Supplementary Fig. S1C). Further research was mostly performed with *Sliaa27-1*, and the observed phenotypes were validated with *Sliaa27-2*.

*E* has a central role in auxin-mediated compound-leaf morphogenesis. To investigate the possible involvement of *SlIAA27* and the functional relationship between *E* and *SlIAA27* in compound-leaf development, we examined leaf morphology in an array of genotypes carrying one or two copies of mutant *Sliaa27-1*, *e* or both (Fig. 2A, B). A single *Sliaa27-1* mutant showed a reduction in the total number of leaflets relative to the wild type (WT), while maintaining well-defined and clearly separated leaflets without evident ectopic intercalary blade growth. The reduction of *Sliaa27-1* total leaflets reflected a reduction in primary, secondary, and intercalary leaflets (Supplementary Fig. S2A-H). In contrast, the *e* mutant had ectopic blade growth in the intercalary regions, leading to reduced leaflet separation and a simplified leaf, as previously described (Wang *et al*., 2005; Koenig *et al*., 2009; Ben-Gera *et al*., 2016). Reducing the *E* dose in the *Sliaa27-1* background gradually simplified leaf shape, mainly due to increased leaflet fusion. This trend peaked in the *e Sliaa27-1* double mutant, in which the leaves were completely simple with little or no distinction between individual leaflets (Fig. 2A, B; Supplementary Fig. S2I). Characterization of *Sliaa27-2* and *e Sliaa27-2* mutants validated these observed leaf phenotypes (Supplementary Fig. S2 E-I).

**Fig. 2:**
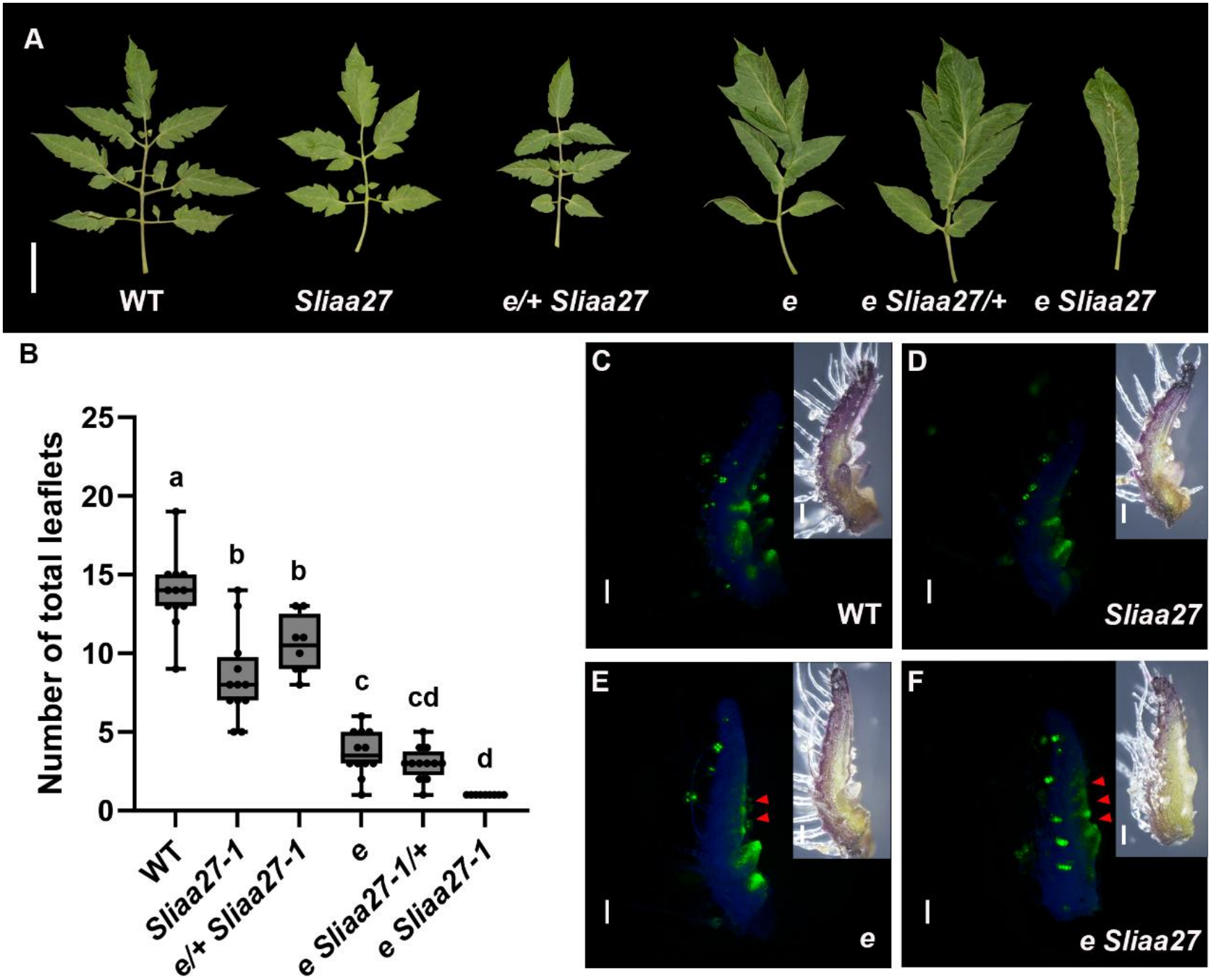
E and SlIAA27 promote leaf complexity. (A) Representative mature 5^th^ leaves of the indicated genotypes. Scale bar=5 cm. (B) Quantification of the total number of leaflets in the 5^th^ leaf. Boxes represent the interquartile range, central lines indicate medians, and whiskers extend from the minimum to the maximum values. Dots represent individual measurements. Different letters indicate statistically significant differences among genotypes (one-way ANOVA followed by Tukey’s multiple comparisons test, *P*<0.05, n=8-12. (C-F) Stereomicroscope images of leaf primordia at stage P3 of the indicated genotypes in plants expressing *DR5:VENUS*. Red arrows point to intercalary regions with ectopic DR5 expression. Insets depict the corresponding bright-field images, showing early leaf development. Scale bar=0.1 mm.

To understand the developmental basis of the simplified leaf forms, we examined developing leaf primordia using stereoscopic imaging and the auxin-response reporter *DR5:VENUS*. In WT and *Sliaa27-1* mutant primordia, leaflet initiation sites were clearly distinguishable, and leaflet primordia were fully separate from each other. The *DR5:VENUS* reporter showed distinct, separate expression at leaflet initiation sites and developing leaf vasculature, and was clearly absent from the intercalary domains between initiating leaflet primordia (Fig. 2C, D). In *e* mutants, clear leaflet primordia were visible, but ectopic growth occurred in the intercalary regions between leaflet primordia, resulting in less distinct leaflet boundaries, as previously reported (Ben-Gera *et al*., 2012). Ectopic DR5:VENUS signal was observed in the intercalary regions between leaflet primordia (Fig. 2E). The signal expansion was further enhanced in the *e Sliaa27-1* double mutant, where it was more uniformly distributed, with less distinct local maxima compared with the *e* mutant (Fig. 2F).

Together, these findings indicate that *E* and *SlIAA27* have both distinct and functionally-overlapping functions in compound-leaf development. *SlIAA27* is important for leaflet initiation, and leaflet separation is mainly controlled by *E*, with a more minor role for *SlIAA27*, which was exposed in the background of the *e* mutant

### *SlIAA27* is important for robust plant architecture, with a minor role for *E*

Phenotypic characterization of the *Sliaa27-1* mutant revealed instability in plant architecture (Fig. 3). A subgroup of *Sliaa27* mutants had a compact, bushy-like appearance. This subgroup was designated “strong”, whereas plants not showing a strong effect on plant architecture were designated “weak” (Figure 3 A, C, D). To estimate the penetrance of the strong phenotype, we examined the frequency of individuals with a strong or a weak phenotype in two independent experiments. The proportions of the two phenotypic groups differed between the two experiments, indicating that phenotypic penetrance is not consistent across growing environments (Supplementary Fig.S3A). Interestingly, some phenotypic aspects, such as leaf complexity, were similar between the two phenotypic groups and therefore analyzed together. Single *e* mutants did not show similar growth alterations, but occasionally enhanced the *Sliaa27* phenotype (Figure 3 A-H).

**Fig. 3:**
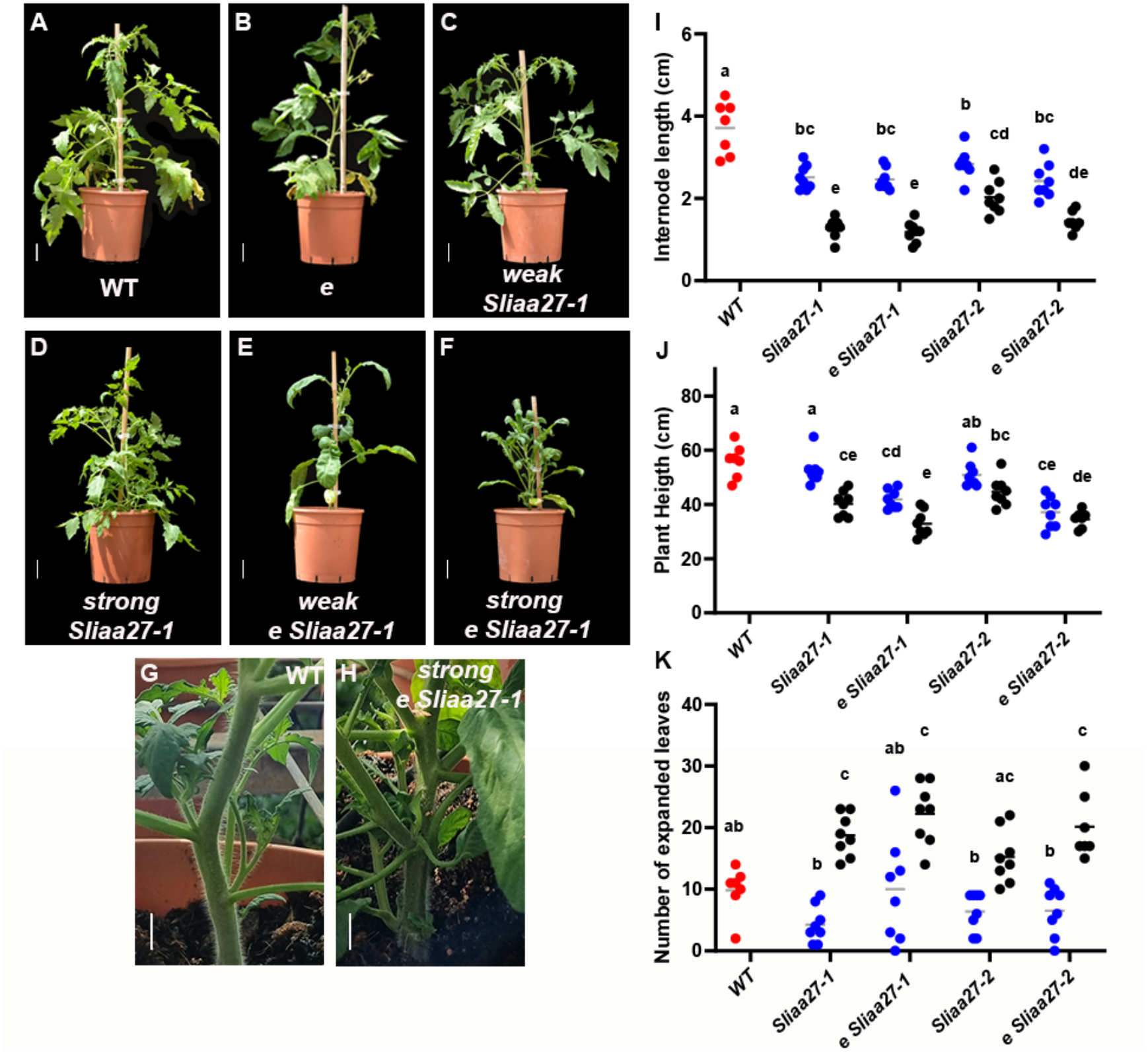
*Sliaa27* mutants alter plant architecture, with a minor enhancing effect of *e*. (A-F) Representative 2-month-old plants of the indicated genotypes. (G-H) Lower stems of the indicated genotypes. (I-K) Quantifications of mean internode length (cm, I), plant height (cm, J), and total number of expanded leaves on axillary shoots as a measure of axillary-shoot elaboration (K). Measurements of internode length and number of expanded leaves were performed on the first 5 main-stem internodes (6 nodes). Dots represent individual plants, and horizontal lines indicate means. Red, blue, and black dots stand for WT plants, plants with weak phenotypes, and plants with strong phenotypes, respectively. Different letters indicate statistically significant differences among groups within each panel (Tukey’s multiple comparisons test. *P*<0.05). n=7-8 plants per group.

To understand the developmental basis of the bushy phenotype, we compared plant height, internode length, and the total number of expanded leaves on developing axillary branches between WT, *Sliaa27*, and *e Sliaa27* plants (Fig. 3). The two phenotypic categories were quantified separately. Single *Sliaa27* mutants of both alleles and in both phenotypic categories had shorter internodes relative to the WT, with the strong phenotypic category showing more severe internode shortening (Fig. 3I). Plants were significantly shorter in strong *Sliaa27* mutants (Fig. 3J). While the number or length of released axillary branches was not significantly different among the genotypes (Supplementary Fig. S3B-C), mutants with the strong phenotype appeared bushy in comparison to the WT and the weak mutants. We therefore quantified the number of expanded leaves on axillary branches as a measure of axillary branch development. Single, strong *Sliaa27-1* mutants had a significantly higher number of expanded leaves on axillary shoots in comparison to their siblings with the weak phenotype, while in the *Sliaa27-2* allele this effect was not statistically significant (Fig. 3K). Therefore, total plant height, internode length and the degree of axillary branch development all contributed to the compact and dense appearance of the *Sliaa27* mutants. The effect of introducing the *e* mutant into the *Sliaa27* background varied among these traits. *e* further reduced plant height of *Sliaa27* plants with the weak phenotype and of *Sliaa27-2* plants with the strong phenotype (Fig. 3J), whereas internode length and the number of expanded leaves were not significantly affected by *e* (Fig. 3I, K).

These results indicate that *SlIAA27* plays an important role in the control of plant architecture, particularly plant height, internode elongation and elaboration of axillary branches. *E* plays a more modest role in these processes, but in the absence of an intact *SlIAA27* it contributes to plant height. The *Sliaa27* mutant background thus enabled to detect the minor role of *E* in plant height. Together, the existence of the two closely related genes with partially overlapping functions appears to contribute to phenotypic stability and robustness. The existence of weak and strong phenotypes within the same mutant genotypes indicates incomplete phenotypic penetrance under the examined growth conditions and further supports a role for these Aux/IAA genes in phenotypic robustness.

### *e Sliaa27* mutants have elongated fruits

Fruits of the double *e Sliaa27* mutants were substantially elongated in comparison to the WT. *e* single mutants were previously associated with elongated fruits, although this phenotype appears to depend on growth conditions and genetic background (Mazzucato *et al*., 2015; Abe-Hara *et al*., 2021; Carvalho Jr *et al*., 2025). Single *Sliaa27-1* and *e* mutants had a minor effect on fruit shape, and *Sliaa27-1* enhanced the elongated-fruit phenotype of both homozygous and heterozygous *e* (Figure 4A). To quantify fruit shape, we calculated a “fruit-shape index”, by measuring and calculating fruit length/width. Single *Sliaa27-1* and *e* mutants showed a modest, significant increase in the fruit-shape index compared with the WT, reflecting the slightly elongated fruit shapes. Adding *Sliaa27-1* mutant alleles to the *e* background further increased the fruit-shape index, indicating increased fruit elongation, with the double mutant showing the strongest phenotype of markedly elongated fruits (Fig. 4A and B). Strong and weak *Sliaa27-1* mutants had a comparable effect on fruit and ovary shape (Supplementary Fig. S4J) and were therefore grouped together for this phenotype. *e Sliaa27-2* mutants also had elongated fruits (Supplementary Fig. S4A-D). Therefore, the *e* background exposed a role for *Sliaa27* in fruit shape.

**Fig. 4:**
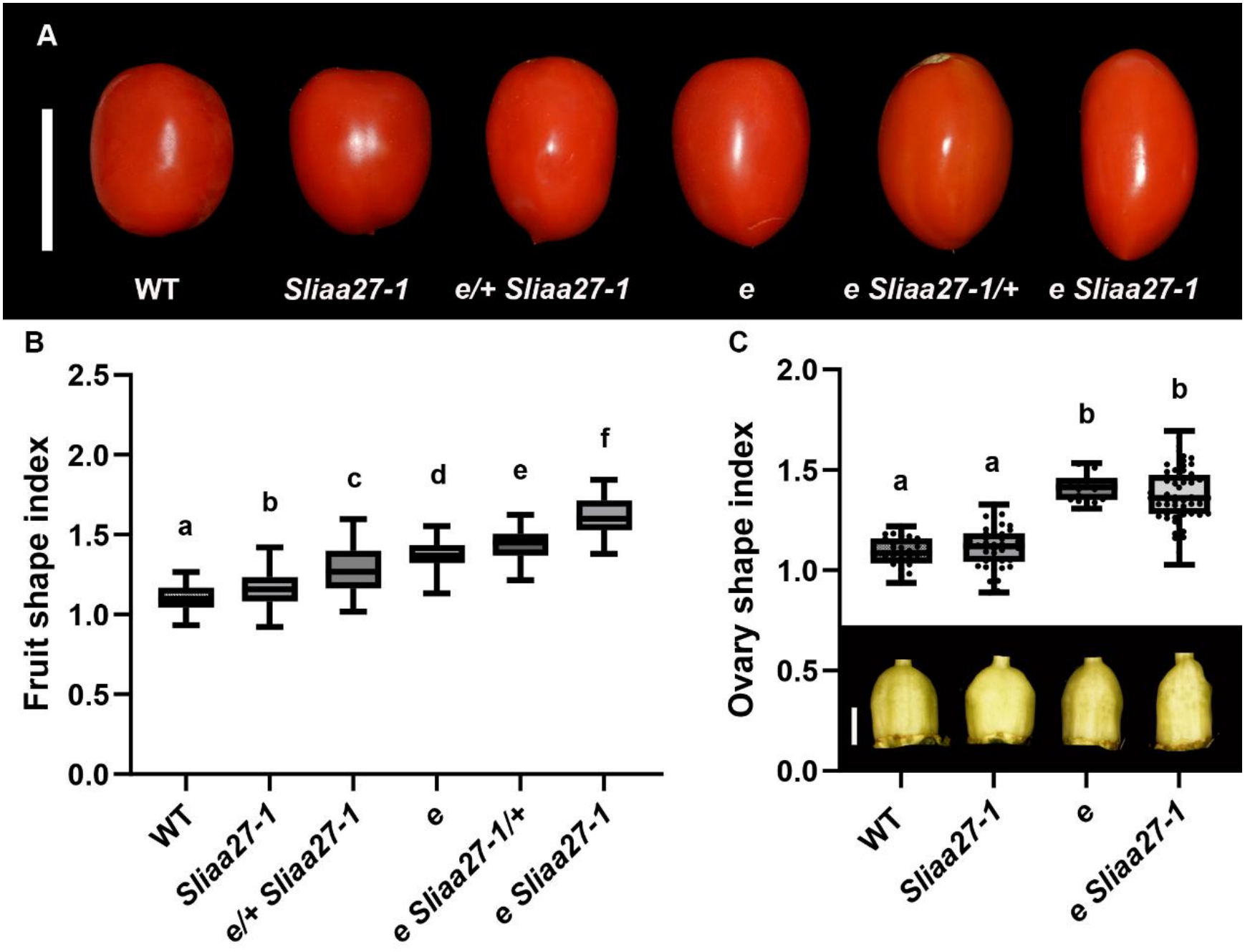
Gene dosage of *E* and *SlIAA27* affects ovary and fruit shape. (A) Representative mature red fruits of the indicated genotypes. Scale bar: 5 cm. (B) Fruit shape index, calculated as fruit length/width of mature red fruits. n= 42-56 fruits per group. (C) Ovary shape index, calculated as ovary length/width at anthesis. Dots represent individual measurements. n=23-56 ovaries per group. Below the box plots are stereomicroscope images of representative ovaries. Scale bar: 1 mm. In (B) and (C), boxes represent the interquartile range, central lines indicate medians, and whiskers extend from the minimum to the maximum values. Different letters indicate statistically significant differences among genotypes within each category (Dunnett’s T3 multiple comparisons test. *P*<0.05).

To determine whether the elongated fruit shape occurs already in the ovary and before fruit set, we examined ovary morphology at anthesis. The ovary shape index was similar between *Sliaa27-1* and the WT. Both *e* and *e Sliaa27* ovaries had a significantly increased shape index relative to the WT, with no significant difference between them (Fig. 4C). As mature fruits of the *e Sliaa27-1* double mutant were significantly more elongated than those of the *e* single mutant, these findings suggest that the enhanced fruit elongation observed in the double mutant may involve additional processes taking place during subsequent fruit development.

### Flower-organ fusion in *e Sliaa27* mutants contributes to the elongated-fruit phenotype

To further understand the developmental basis of the elongated fruits, we examined flower morphology of the different mutant combinations. This revealed a slight basal sepal fusion in single *e* flowers. The double mutant had a substantially enhanced flower-organ fusion – the sepals were fused at their basal 2/3 part, and stamen fusion was enhanced relative to the WT (Fig. 5A-J). This appeared to physically constrain the radial expansion of the ovary, potentially leading to a more pronounced longitudinal growth relative to the radial growth and to the elongated fruit shape (Fig. 5I-J). Moreover, at 8 days after anthesis, *e* and *Sliaa27-1* had bigger and much more developed fruitlets compared to the WT, potentially further contributing to the radial-growth restriction (Fig. 5K-M). To assess whether the flower-organ fusion contributes to the elongated mature fruit shape, we removed sepals, petals and stamens from flowers 1-2 days before anthesis, and compared the resulting fruit shape to that of untouched flowers. We hypothesized that removing the constraining envelope may relieve mechanical constraints on the developing ovary and fruitlet, allowing unrestricted radial expansion. Indeed, envelope removal rescued the *e Sliaa27* fruit phenotype, restoring the fruit-shape index to the WT value (Fig. 5N-P). Therefore, the accelerated fruitlet growth together with the restriction by the fused organs contributes to the elongated fruit shape of the *e Sliaa27* double mutant.

**Fig. 5:**
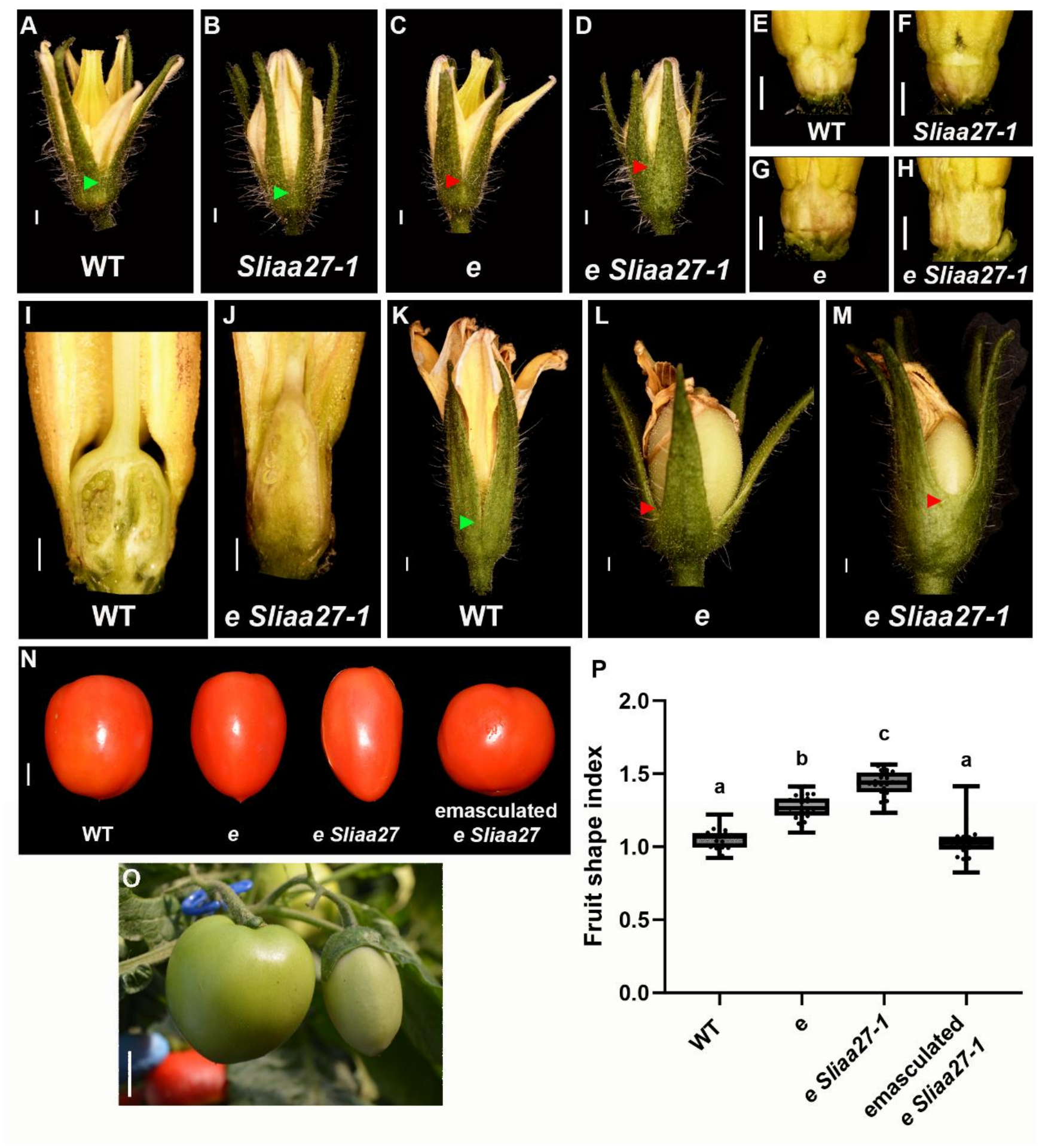
Flower-organ fusion contributes to the elongated fruit shape of *e Sliaa27* mutants. (A-D) Flower buds of the indicated genotypes at anthesis. Scale bar: 1 mm. (E-H) Zoom in on the stamen cone in the region surrounding the ovary. Scale bar: 1 mm. (I-J) Longitudinal hand sections of ovaries and stamens at anthesis. Scale bar: 0.5 mm. (K-M) Fruitlets 8 days after anthesis, showing the accelerated fruitlet growth and sepal fusion in *e* and *e Sliaa27-1* mutants. Scale bar: 1 mm. (N) Representative mature red fruits of the indicated genotypes and treatment. Scale bar: 1 cm. (O) Image of green *e Sliaa27-1* fruits developing on the plant following emasculation 1-2 days before anthesis (left, marked with a blue ring), or without manipulation (right). Scale bar: 1 cm. (P) Fruit -shape index of the indicated genotypes and treatment. Dots represent individual measurements. Boxes represent the interquartile range, central lines indicate medians, and whiskers extend from the minimum to the maximum values. Different letters indicate statistically significant differences among genotypes (Tukey’s multiple comparisons test. *P*<0.05). n= 20-25 fruits per group. Green and red arrowheads in A-D and K-M indicate normal sepal separation and petal fusion, respectively.

Additional boundary specification phenotypes were occasionally observed in strong *e Sliaa27* mutants, including fused flowers, pistils, fruits or rachis and stems (Supplementary Fig. S5A-C, I), deformed ovaries (Supplementary Fig. S5E-F), and ectopic SAMs on leaves (Supplementary Fig. S5G, H).

### Altered pistil morphology is associated with increased *SlNAM2* **expression**

Examination of the mutant pistils revealed alterations in pistil morphology, including enlarged stigma, and shorter, wider styles in the double mutants of the strong phenotypic category (Fig. 6A-O). We therefore quantified these traits in the different mutant combinations. The *e* mutant exhibited a significant reduction in stigma area, whereas style length and width were similar to those of the WT. Interestingly, weak *Sliaa27-1* plants developed significantly longer and narrower styles, while no significant difference in these parameters was observed in single strong *Sliaa27-1* mutants (Fig. 6H-O). Stigma of strong but not weak *Sliaa27-1* mutants were enlarged relative to the WT (Fig. 6A-G). The double mutant exhibited the most dramatic phenotypes, together with a remarkable difference between the weak and strong phenotypic classes. While weak *e Sliaa27-1* pistils showed reduced stigma area and WT-like style parameters, similar to single *e* mutants, strong *e Sliaa27-1* mutants displayed a dramatically enlarged stigma and significantly shorter and wider styles compared to the WT and all other mutant groups (Fig. 6A-O). Together, these findings indicate distinct effects of the mutations on different aspects of pistil development, with the most significant morphological alteration in the strong *e Sliaa27-1* double mutant. The function of *E* and *SlIAA27* in organ separation and pistil morphology was exposed in the double mutant with no, minor or even opposite effects of the single mutants.

**Fig. 6:**
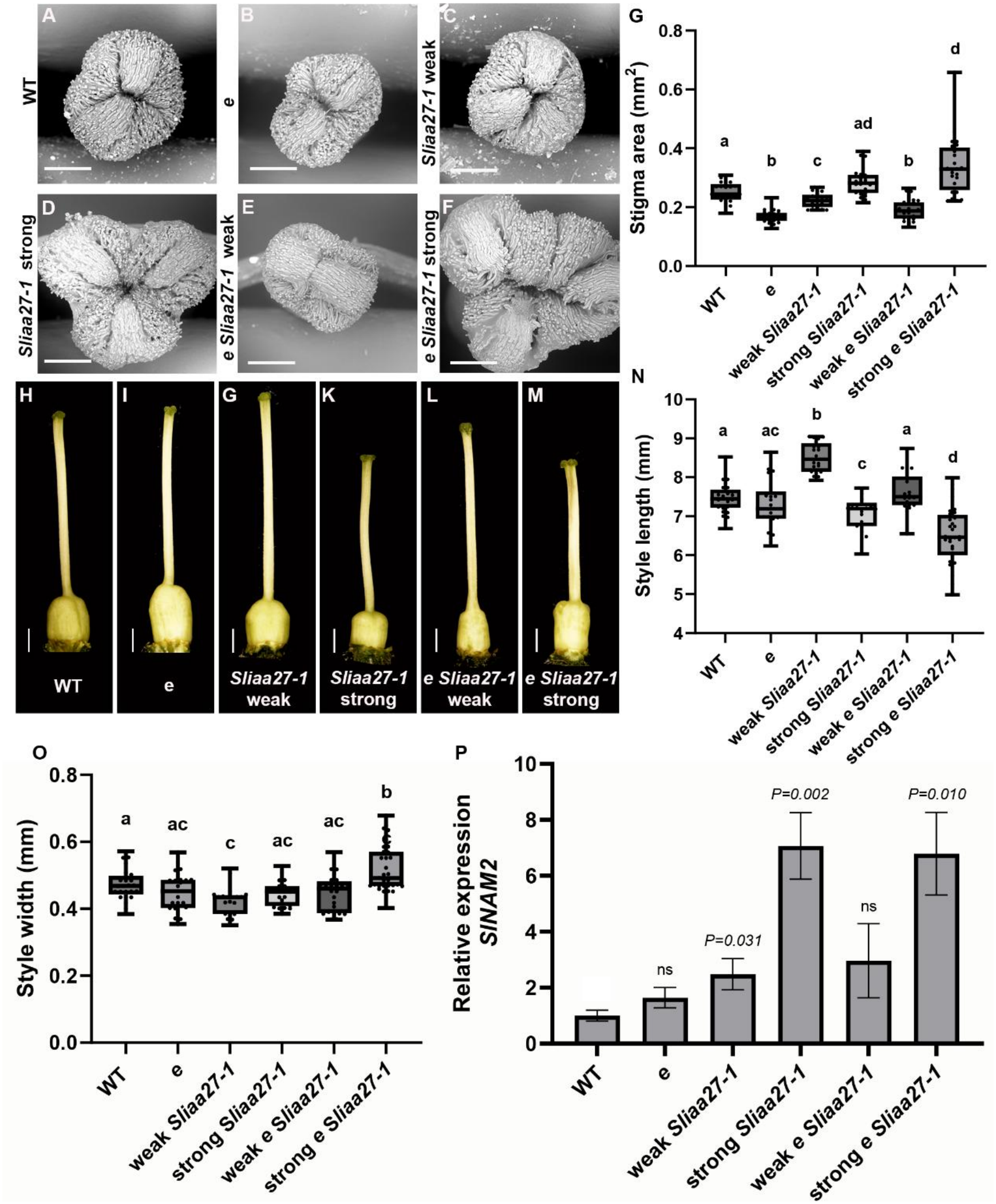
Strong *Sliaa27* and *Sliaa27 e* mutants cause distorted pistil morphology. (A-F) Scanning electron microscope images of stigma from the indicated genotypes and phenotypic groups. Scale bars: 200 µm. (G) Quantification of stigma area (mm^2^) in the indicated genotypes and phenotypic groups. n=21-24. (H-M) Stereomicroscope images of pistils at anthesis. Scale bar: 1mm. (N, O) Quantification of style length (N, mm, n=20-32), and style width (O, mm, n=20-31). Boxes represent the interquartile range, central lines indicate medians, and whiskers extend from the minimum to the maximum values. Different letters indicate statistically significant differences among genotypes within each category (Dunnett’s T3 multiple comparisons test. *P*<0.05). (P) Relative expression of *SlNAM2* in 1.5 mm-long buds of the indicated genotypes and phenotypic groups. Data are presented as fold change relative to WT, Mean ± SE (n= 4-6 biological replicates). Statistical significance relative to the WT, determined using a *t*-test, is indicated above each bar. ns – not significant.

The flower-organ fusion and pistil-morphology alterations observed in the strong double mutants appeared strikingly similar to phenotypic aspects caused by altered activity of *SlNAM2,* encoding a NAC transcription factor associated with the specification of flower-organ boundaries (Hendelman *et al*., 2013). Interestingly, some of the *e Sliaa27* phenotypes resembled those of *SlNAM2* silencing, while others resembled *SlNAM2* overexpression phenotypes. We therefore examined the effect of the different mutants on *SlNAM2* expression in in 1.5 mm flower buds. *SlNAM2* expression was modestly increased in weak *Sliaa27-1* mutants, and substantially elevated in strong *Sliaa27-1* and *e Sliaa27-1* mutants compared with the WT. (Fig. 6P). There was no change in the expression of *GOB*, a close homolog of *SlNAM2*, in the different genotypes (Supplementary Fig. S1D). Therefore, *E* and *SlIAA27* may repress *SlNAM2* expression.

### Loss of *SlIAA27* in the *e* mutant background stabilizes parthenocarpic fruit set

While mutations in *E* or downregulation of its expression have been reported to occasionally lead to the development of parthenocarpic fruits independently of fertilization in several tomato genetic backgrounds and growth conditions (Wang *et al*., 2005; Saito *et al*., 2011; Hu *et al*., 2018, 2023), the *e* allele used in this study (e3335) (Berger *et al*., 2009) varied among seasons with respect to fertilization-independent fruit set. This inconsistency may reflect differences in genetic background, allelic variation, or environmental conditions. To investigate the contribution of *SlIiaa27-1* to parthenocarpic fruit set, flowers of the genotypic array used in this study were emasculated 1 day before anthesis, and fertilization-independent fruit set was examined in two different growing locations. In both growth conditions, no fruit set was observed following emasculation in WT, single *e* or single *Sliaa27-1* mutants. In contrast, adding *Sliaa27-1* alleles to the *e* background resulted in parthenocarpic fruit development following emasculation, which was already observed in *e Sliaa27-1/+* plants, and increased substantially in the *e Sliaa27-1* double mutants, with fruit-set rates of 53% and 32% in the different experiments (Fig. 7). These results suggest a potential gene-dosage-dependent effect of these two genes in regulating pollination-independent fruit set. It further highlights how the plant uses closely-related homologs for phenotypic robustness.

**Fig. 7:**
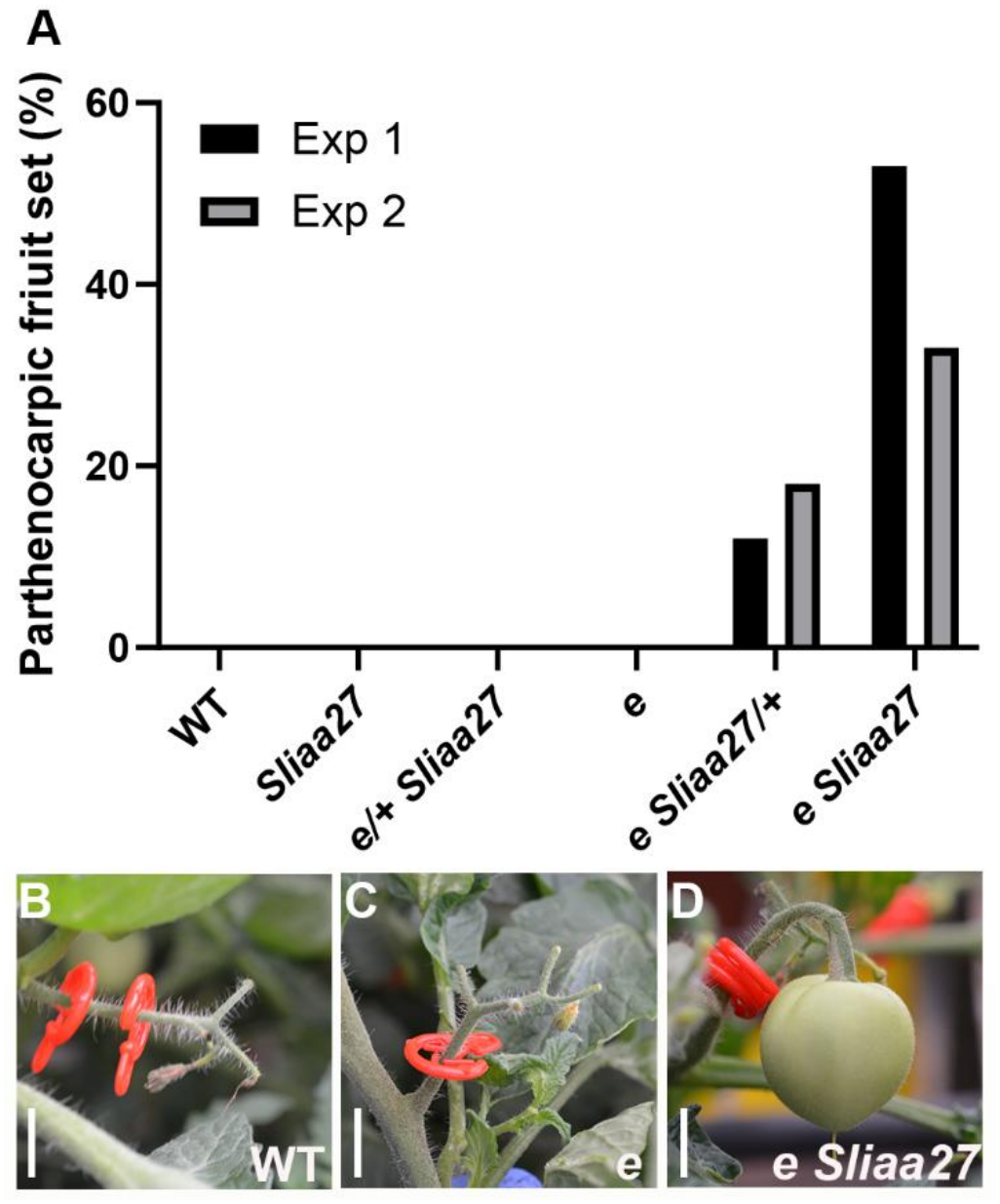
*Sliaa27 e* double mutants stabilize parthenocarpy. (A) Percentage of fruit set following emasculation in two independent emasculation experiments. Experiment 1 (Exp 1): n=60 flowers emasculated per genotype (black bars); Experiment 2 (Exp 2): n=40 flowers per genotype (gray bars). (B-D) Representative inflorescences following flower emasculation. Scale bar:1 cm.

## Discussion

In flowering plants, genes encoding players in the canonical transcriptional auxin signaling pathway belong to gene families with multiple members (Okushima *et al*., 2005; Overvoorde *et al*., 2005; Jain *et al*., 2006; Wang *et al*., 2007; Audran-Delalande *et al*., 2012; Prigge *et al*., 2020). Work with stabilized Arabidopsis gain-of-function mutants or transgenes were very informative with respect to the overall functions of Aux/IAAs (Reed, 2001; Israeli *et al*., 2020; Wen *et al*., 2025), but loss-of-function or reduced-function mutants are essential to elucidate the developmental roles of specific Aux/IAAs, and the functional overlap among them. The potential functional overlap also likely masks some of the important roles of Aux/IAA genes. Gene-silencing studies in tomato and other species significantly promoted the understanding of the function of specific Aux/IAA (Wang *et al*., 2005; Chaabouni *et al*., 2009; Bassa *et al*., 2012; Deng *et al*., 2012; Su *et al*., 2014). However, phenotypes resulting from RNAi-mediated suppression may result from reduced function of several related genes, and conversely may not reveal the full potential phenotypic effect. Here, we addressed these questions for the two closely related tomato Aux/IAAs *E* and *SlIAA27* by generating CRISPR/Cas9-based mutations that impaired the function of *SlIAA27* and characterizing single *Sliaa27* mutants and double *e Sliaa27* mutants.

Previously, *SlIAA27* suppression via RNAi was shown to lead to an array of phenotypic alterations, including reduced auxin sensitivity, light-green leaves, pointed ovaries with a reduced number of ovules, and small, seedless fruits, strigolactone biosynthesis and ethylene-related processes. An effect on leaf shape was not reported (Bassa *et al*., 2012; Guillotin *et al*., 2017). Interestingly, while *Sliaa27* leaves are also light green, most of the phenotypic alterations reported for *SlIAA27* RNAi were not observed in single *Sliaa27* mutants in the current study. Conversely, *Sliaa27* mutants had phenotypic alterations not reported for the RNAi lines, most notably simplified leaves. Several of the RNAi phenotypes were common with double *Sliaa27 e* mutants (see below). Therefore, the differences may result from the RNAi line suppressing additional related genes, or from the different genetic background.

The current and previous studies revealed both shared and specific roles for Aux/IAAs. Some phenotypes were common for the suppression of several different Aux/IAAs, including reduced auxin sensitivity and shorter plants (Chaabouni *et al*., 2009; Bassa *et al*., 2012; Deng *et al*., 2012; Liu *et al*., 2018). Interestingly, RNAi based suppression of potato *StIAA2* led to an opposite phenotype of taller plants (Kloosterman *et al*., 2006). Several unique roles have been revealed for specific tomato Aux/IAAs. For example, *Sliaa27* and *e* mutants were shown here and before to affect leaf shape, reduced *StIAA2* and *SlIAA3* expression affected petiole position, *SlIAA15* antisense lines affected trichome formation and leaf cell size, *SlIAA3* RNAi lines had exaggerated apical hook in the dark, and *SlIAA17* RNAi lines had larger fruits with a thicker pericarp due to larger cells (Wang *et al*., 2005, 2009; Kloosterman *et al*., 2006; Chaabouni *et al*., 2009; Deng *et al*., 2012; Su *et al*., 2014). Interestingly, in contrast to *Sliaa27*, *SlIAA15* antisense lines had darker green leaves. These findings highlight the importance of dissecting the specific roles of individual Aux/IAA genes in the natural genomic context and the investigation of Aux/IAA function in non-model and crop species. The characterization of higher-order mutants as shown here further exposes roles of Aux/IAAs not revealed by single mutants or RNAi plants. Cumulatively, these studies uncover how flowering plants utilize the expanded family of Aux/IAA genes to develop a combination of robustness and flexibility by retaining functional overlap alongside the evolution of unique roles, including occasional instances of antagonizing roles. This enables developmental- and environmental-context specific interpretation of auxin.

### Partial functional overlap between E and SlIAA27

Dissection of the interaction between *e* and *Sliaa27* revealed both overlapping and unique functions for *E* and *SlIAA27*. The single mutants revealed distinct roles in compound-leaf morphogenesis, with *SlIAA27* affecting leaflet initiation, and *E* restricting lamina growth between developing leaflets. In line with these findings, leaflet initiation and blade expansion were found to be at least partially separate developmental processes (Koenig *et al*., 2009; Du *et al*., 2020; Martinez *et al*., 2021). Compound-leaf development was shown to require proper regulation of leaflet initiation and separation through spatially restricted auxin response (Ben-Gera *et al*., 2012). Alongside these distinct roles, the double mutants also exposed functional overlap between *E* and *SlIAA27* in leaflet separation, as *Sliaa27-1/+* and homozygous *Sliaa27-1* gradually enhanced the *e* leaflet-fusion phenotype. Therefore, these two genes have a partially overlapping function in the specification of an intercalary domain with restricted growth.

Auxin is a central regulator of shoot architecture, contributing to stem elongation and apical dominance (Domagalska and Leyser, 2011; Gallavotti, 2013; Wang *et al*., 2018). Downregulation of Aux/IAA members, including *E*, has previously been reported to alter apical dominance and plant architecture (Wang *et al*., 2005; Chaabouni *et al*., 2009; Deng *et al*., 2012; Mazzucato *et al*., 2015). The short stature, reduced internode length and more developed axillary branches in strong *Sliaa27* and *e Siaa27* (Fig. 3I-K) suggest an altered coordination between the growth of the main and lateral shoots, and may be associated with reduced apical dominance. Interestingly, adding *e* to the *Sliaa27* background further reduced plant height, but had no significant effect on internode length and axillary shoot development.

Auxin regulates ovary and fruit shape by modulating cell proliferation and expansion (De Jong *et al*., 2009; Damodharan *et al*., 2016; Wang *et al*., 2019). Exogenous auxin application promoted tomato ovary and fruit elongation, and auxin-related pathways were altered in mutants with elongated fruits such as *sun*, *ovate* or *La-2* (Wang *et al*., 2019; Carvalho Jr *et al*., 2025). SlAux/IAA genes were found to have opposite effects on fruit shape: *SlIAA17* silencing led to rounder fruits, whereas downregulation of *SlIAA27* reduced fruit width without affecting fruit length (Bassa *et al*., 2012; Su *et al*., 2014). The current study revealed partially overlapping functions of *E* and *SlIAA27* in the regulation of fruit shape. *e* mutants also had elongated ovaries, but these could not fully explain the fruit elongation phenotype, as ovary shape was similar between *e* and e *Sliaa27* (Fig. 3C), while mature *e Sliaa27* fruits were more elongated than *e* fruits (Fig. 3A-B). *e* mutants were previously shown to cause mild sepal fusion, which was associated with reduced and less distinct auxin maxima (Mazzucato *et al*., 2015; Goldental-Cohen *et al*., 2017). The sepal and stamen fusion were substantially enhanced in the double mutant (Fig. 5C, D, G, H). Together with the accelerated growth of *e* and *e Sliaa27* fruitlets (Fig. 5L-M), and the suppression of the elongated-fruit phenotype by removal of outer flower organs, this suggested mechanical constraint as an additional cause of fruit elongation. Mechanical constraints imposed by adjacent floral tissues have been proposed to influence fruit shape in plants with suppressed *SlIAA17* expression (Su *et al*., 2015). Furthermore, flower-organ removal partially reduced fruit elongation and pear-fruit shape in the tomato cultivar Radana and in the *slmyb3r3* mutant (Zheng *et al*., 2022). Therefore, *E* and *SlIAA27* regulate fruit morphology through a combination of an effect on initial ovary shape and an effect on flower-organ separation.

Auxin signaling and *E* have been shown to be involved in pistil growth and morphogenesis (Nemhauser *et al*., 2000; Larsson *et al*., 2013; Moubayidin and Østergaard, 2014; Goldental-Cohen *et al*., 2017; Israeli *et al*., 2023). Moreover, *SlIAA27* RNAi lines had abnormal reproductive organs and reduced fertility (Bassa *et al*., 2012). The pistil and stigma phenotypes of *the e Sliaa27* double mutants shown here indicate that these genes partially overlap in regulating pistil development (Fig. 6). Interestingly, overexpression of a miR164-resistant version of SlNAM2 resulted in shorter styles, wider pistils, and dwarf tomato plants (Hendelman *et al*., 2013), similar to severe *Sliaa27* and *e Sliaa27* plants. Together with the elevation in *SlNAM2* expression in floral buds of this specific phenotypic class within the genotypic group (Fig. 6P), this suggests that *SlNAM2* may contribute to the variable penetrance of the mutant phenotype. Whether the elevation in *SlNAM2* mediates these phenotypes or reflects them is an open question.

While reduction *E* activity has been shown to promote parthenocarpic fruit formation (Wang *et al*., 2005; Mazzucato *et al*., 2015; Goldental-Cohen *et al*., 2017; Ueta *et al*., 2017; Hu *et al*., 2018), under our experimental conditions, the *e* single mutant did not produce any fruits after emasculation (Fig.7), supporting the previously reported variable penetrance and expressivity of fruit parthenocarpy in *e* (Saito *et al*., 2011; Mubarok *et al*., 2023; Lu *et al*., 2025). Previous studies demonstrate enhanced parthenocarpy when combining *e* with alterations in auxin and gibberellin signaling components (Hu *et al*., 2018) highlighting the potential of *e* as a sensitized genetic background for understanding the regulation of fruit set. Here, this genetic background enabled us to uncover a role for *SlIAA27* in the repression of fertilization-independent fruit development, as combining the *Sliaa27*-*1* mutant allele into the *e* background enhanced pollination-independent fruit set, thus strongly stabilizing parthenocarpic fruit set. This indicates that *E* and *SlIAA27* both contribute to the repression of fruit set before pollination.

### Interaction with ARF

The canonical role of Aux/IAA genes is to bind and inhibit the activity of class A ARF proteins, which are thought to act as transcriptional activators. Therefore, plants with reduced Aux/IAA activity would be expected to have opposite phenotypes to those of the relevant class A ARFs. In agreement, a subset of the reproductive phenotypes of *e Sliaa27* are opposite to the phenotypes of the *Slarf8a Slarf8b* mutants. For example, *Slarf8a Slarf8b* have reduced stigma development, and *e Sliaa27* are shown here to have elaborated stigma (Hu *et al*., 2023; Israeli *et al*., 2023). Interestingly, however, other phenotypes are to the same direction in the two double mutants, for example, the short styles and the short plant stature (Israeli *et al*., 2023; Man *et al*., 2026). *Slmp/Slarf5* tomato plants were also found to be short (Lin *et al*., 2024). *e Sliaa27* and *Slarf8a Slarf8b* both have parthenocarpic fruits, and there appears to be a complex interaction network among *SlARF8A* and *B*, *E*, *SlIAA27* and *SlmiR167* regulating the timing and progress of fruit development (Hu *et al*., 2018, 2023; Israeli *et al*., 2023; Man *et al*., 2026). In the context of leaf development, *Slmp*, *Slarf19a* and *Slarf19b* all showed increased leaflet separation and a more pronounced intercalary domain, which is the opposite of the *e* phenotype of ectopic blade growth in the intercalary domain. This phenotype is further enhanced in higher-order mutants, and these *Slarf* mutants suppress the ectopic blade growth of *e*, in agreement with *E* repressing these class A ARFs. However, these mutants also show reduced leaflet initiation, similar to the phenotype of *Sliaa27* shown here (Israeli *et al*., 2019). The similar phenotypes could result from feedback regulation involving additional ARFs, or from an inhibiting effect of the Aux/IAA-ARF complex in low auxin. It therefore appears that the interaction between class A ARF and Aux/IAA is context-dependent and not always simply an antagonistic interaction.

In summary, we show that *aux/iaa* mutant combinations enable to expose unique natural roles of Aux/IAAs, with each mutant acting as a sensitized background to expose novel roles in the double mutant. The results expose both unique and shared tasks of two Aux/IAAs and their roles in balancing flexibility and robustness in plant development.

## Supplementary data

The following supplementary data are available.

Table S1. Primer used in this study, including sequences, gene names and IDs, purpose and references.

Fig. S1. The effect of the analyzed mutants on E, SlIAA27, and GOB expression.

Fig. S2. Quantification of the different leaflet categories and validation of the leaflet phenotype using two Sliaa27 mutant alleles.

Fig. S3. Variable penetrance of plant-architecture-related phenotypes.

Fig. S4. Elongated fruits and ovaries in e Sliaa27 mutants: Additional characterization and validation of fruit and ovary shape.

Fig. S5. Pleotropic vegetative and reproductive effects of strong e Sliaa27 double mutants.

## Acknowledgements

We are grateful to Amir Bahu for continuous discussions, help and support, and to Avital Goldblat, Ofir Aloni, Sapir Oz Getahun and Alon Assaf Atzlan for assistance with the experiments.

## Author contribution

NG, AI, NT and NO conceptualized and designed the research. NG, AI, NT and NM performed the experiments and analyzed the data. NG and NO wrote the first draft of the manuscript. All authors contributed to the writing and editing of the manuscript. NO supervised the research and acquired funding.

## Data availability

The raw data that support the findings of this study will be made available as a Supplementary dataset. The gene sequences used in this article are available from the SOL Genomics Network (https://solgenomics.net/). The Solyc gene numbers are provided in the Materials and Methods section of the manuscript.

## Abbreviations

ARF: AUXIN RESPONSE FACTOR
Aux/IAA: AUXIN/INDOLE-3-ACETIC ACID INDUCIBLE
PB1: Phox and Bem1
SAM: shoot apical meristem
WT: wild type.

## References

Abe-Hara C, Yamada K, Wada N, Ueta R, Hashimoto R, Osakabe K, Osakabe Y. 2021. Effects of the sliaa9 mutation on shoot elongation growth of tomato cultivars. Frontiers in Plant Science 12, 627832, 10.3389/fpls.2021.627832.

Audran-Delalande C, Bassa C, Mila I, Regad F, Zouine M, Bouzayen M. 2012. Genome-wide identification, functional analysis and expression profiling of the Aux/IAA Gene family in Tomato. Plant and Cell Physiology 53, 659–672, 10.1093/pcp/pcs022.

Bassa C, Mila I, Bouzayen M, Audran-Delalande C. 2012. Phenotypes associated with down-regulation of Sl-IAA27 support functional diversity among aux/IAA family members in tomato. Plant and Cell Physiology 53, 1583–1595, 10.1093/pcp/pcs101.

Ben-Gera H, Dafna A, Alvarez JP, Bar M, Mauerer M, Ori N. 2016. Auxin-mediated lamina growth in tomato leaves is restricted by two parallel mechanisms. The Plant Journal 86, 443–457, 10.1111/tpj.13188.

Ben-Gera H, Shwartz I, Shao MR, Shani E, Estelle M, Ori N. 2012. ENTIRE and GOBLET promote leaflet development in tomato by modulating auxin response. The Plant Journal 70, 903–915, 10.1111/j.1365-313X.2012.04939.x.

Berger Y, Harpaz-Saad S, Brand A, Melnik H, Sirding N, Alvarez JP, Zinder M, Samach A, Eshed Y, Ori N. 2009. The NAC-domain transcription factor GOBLET specifies leaflet boundaries in compound tomato leaves. Development 136, 823–832, 10.1242/dev.031625.

Carvalho Jr A, Vicente MH, Ferigolo LF, et al. 2025. The miR319-based repression of SlTCP2/LANCEOLATE activity is required for regulating tomato fruit shape. The Plant Journal 121, e17174, 10.1111/tpj.17174.

Chaabouni S, Jones B, Delalande C, Wang H, Li Z, Mila I, Frasse P, Latché A, Pech JC, Bouzayen M. 2009. Sl-IAA3, a tomato Aux/IAA at the crossroads of auxin and ethylene signalling involved in differential growth. Journal of Experimental Botany 60, 1349–1362, 10.1093/jxb/erp009.

Chu J, Ang ACH, de Roij M, Strader L, Xu T, Weijers D. 2026. Auxin signaling. Cell 189, 4531–4547, 10.1016/j.cell.2026.06.024.

Damodharan S, Zhao D, Arazi T. 2016. A common miRNA160-based mechanism regulates ovary patterning, floral organ abscission and lamina outgrowth in tomato. The Plant Journal 86, 458–471, 10.1111/tpj.13127.

Deng W, Yang Y, Ren Z, Audran-Delalande C, Mila I, Wang X, Song H, Hu Y, Bouzayen M, Li Z. 2012. The tomato SlIAA15 is involved in trichome formation and axillary shoot development. New Phytologist 194, 379–390, 10.1111/j.1469-8137.2012.04053.x.

Domagalska MA, Leyser O. 2011. Signal integration in the control of shoot branching. Nature Reviews Molecular Cell Biology 12, 211–221, 10.1038/nrm3088.

Du F, Mo Y, Israeli A, Wang Q, Yifhar T, Ori N, Jiao Y. 2020. Leaflet initiation and blade expansion are separable in compound leaf development. The Plant Journal 104, 1073–1087, 10.1111/tpj.14982.

Expósito-Rodríguez M, Borges AA, Borges-Pérez A, Pérez JA. 2008. Selection of internal control genes for quantitative real-time RT-PCR studies during tomato development process. BMC Plant Biology 8, 131, 10.1186/1471-2229-8-131.

Flores-Sandoval E, Eklund DM, Bowman JL. 2015. A Simple Auxin Transcriptional Response System Regulates Multiple Morphogenetic Processes in the Liverwort Marchantia polymorpha. PLoS Genetics 11, e1005207, 10.1371/journal.pgen.1005207.

Gallavotti A. 2013. The role of auxin in shaping shoot architecture. Journal of Experimental Botany 64, 2593–2608, 10.1093/jxb/ert141.

Galli M, Liu Q, Moss BL, et al. 2015. Auxin signaling modules regulate maize inflorescence architecture. Proceedings of the National Academy of Sciences of the United States of America 112, 13372–13377, 10.1073/pnas.1516473112.

Goldental-Cohen S, Israeli A, Ori N, Yasuor H. 2017. Auxin response dynamics during wild-type and entire flower development in tomato. Plant and Cell Physiology 58, 1661–1672, 10.1093/pcp/pcx102.

Gray WM, Kepinski S, Rouse D, Leyser O, Estelle M. 2001. Auxin regulates SCF TIR1-dependent degradation of AUX/IAA proteins. Nature 414, 271–276, 10.1038/35104500.

Guillotin B, Etemadi M, Audran C, Bouzayen M, Bécard G, Combier JP. 2017. Sl-IAA27 regulates strigolactone biosynthesis and mycorrhization in tomato (var. MicroTom). New Phytologist 213, 1124–1132, 10.1111/nph.14246.

Hamann T, Benkova E, Bäurle I, Kientz M, Jürgens G. 2002. The Arabidopsis BODENLOS gene encodes an auxin response protein inhibiting MONOPTEROS-mediated embryo patterning. Genes and Development 16, 1610–1615, 10.1101/gad.229402.

Hamann T, Mayer U, Jürgens G. 1999. The auxin-insensitive bodenlos mutation affects primary root formation and apical-basal patterning in the Arabidopsis embryo. Development 126, 1387–1395, 10.1242/dev.126.7.1387.

He F, Li C, Liu S, Jia Z, Zhu Z, Yang Y, Zhang S, Luo Y, Jia H. 2026. Auxin is involved in NtIAA17-mediated regulation of root development under salt stress in tobacco. Planta 264, 125, 10.1007/s00425-026-05151-3.

Hendelman A, Stav R, Zemach H, Arazi T. 2013. The tomato NAC transcription factor SlNAM2 is involved in flower-boundary morphogenesis. Journal of Experimental Botany 64, 5497–5507, 10.1093/jxb/ert324.

Hernández-García J, Carrillo-Carrasco VP, Rienstra J, et al. 2024. Evolutionary origins and functional diversification of Auxin Response Factors. Nature Communications 15, 10909, 10.1038/s41467-024-55278-8.

Hu J, Israeli A, Ori N, Sun TP. 2018. The interaction between DELLA and ARF/IAA mediates crosstalk between gibberellin and auxin signaling to control fruit initiation in tomato. Plant Cell 30, 1710–1728, 10.1105/tpc.18.00363.

Hu J, Li X, Sun T ping. 2023. Four class A AUXIN RESPONSE FACTORs promote tomato fruit growth despite suppressing fruit set. Nature Plants 9, 706–719, 10.1038/s41477-023-01396-y.

Dello Ioio R, Nakamura K, Moubayidin L, Perilli S, Taniguchi M, T. Morita M, Aoyama T, Costantino P, Sabatini S. 2008. A Genetic Framework for the Control of Cell Division and Differentiation in the Root Meristem. Science 322, 1377–1380, 10.1126/science.1164147.

Israeli A, Capua Y, Shwartz I, Tal L, Meir Z, Levy M, Bar M, Efroni I, Ori N. 2019. Multiple auxin-response regulators enable stability and variability in leaf development. Current Biology 29, 1746–1759.e5, 10.1016/j.cub.2019.04.047.

Israeli A, Reed JW, Ori N. 2020. Genetic dissection of the auxin response network. Nature Plants 6, 1082–1090, 10.1038/s41477-020-0739-7.

Israeli A, Schubert R, Man N, et al. 2023. Modulating auxin response stabilizes tomato fruit set. Plant Physiology 192, 2336–2355, 10.1093/plphys/kiad205.

Jain M, Kaur N, Garg R, Thakur JK, Tyagi AK, Khurana JP. 2006. Structure and expression analysis of early auxin-responsive Aux/IAA gene family in rice (Oryza sativa). Functional and Integrative Genomics 6, 47–59, 10.1007/s10142-005-0005-0.

De Jong M, Wolters-Arts M, Feron R, Mariani C, Vriezen WH. 2009. The Solanum lycopersicum auxin response factor 7 (SlARF7) regulates auxin signaling during tomato fruit set and development. Plant Journal 57, 160–170, 10.1111/j.1365-313X.2008.03671.x.

Kloosterman B, Visser RGF, Bachem CWB. 2006. Isolation and characterization of a novel potato Auxin/Indole-3-Acetic Acid family member (StIAA2) that is involved in petiole hyponasty and shoot morphogenesis. Plant Physiology and Biochemistry 44, 766–775, 10.1016/j.plaphy.2006.10.026.

Koenig D, Bayer E, Kang J, Kuhlemeier C, Sinha N. 2009. Auxin patterns Solanum lycopersicum leaf morphogenesis. Development 136, 2997–3006, 10.1242/dev.033811.

Korasick DA, Westfall CS, Lee SG, Nanao MH, Dumas R, Hagen G, Guilfoyle TJ, Jez JM, Strader LC. 2014. Molecular basis for AUXIN RESPONSE FACTOR protein interaction and the control of auxin response repression. Proceedings of the National Academy of Sciences of the United States of America 111, 5427–5432, 10.1073/pnas.1400074111.

Kumar A, Partap M, Warghat AR. 2026. From growth to survival: Aux/IAA genes in plant development and stress management. Plant Science 362, 112750, 10.1016/j.plantsci.2025.112750.

Larsson E, Franks RG, Sundberg E. 2013. Auxin and the Arabidopsis thaliana gynoecium. Journal of Experimental Botany 64, 2619–2627, 10.1093/jxb/ert099.

Lavy M, Estelle M. 2016. Mechanisms of auxin signaling. Development 143, 3226–3229, 10.1242/dev.131870.

Lavy M, Prigge M, Tao S, Shain S, Kuo A, Kirchsteiger K, Estelle M. 2016. Constitutive auxin response in Physcomitrella reveals complex interactions between Aux/IAA and ARF proteins. eLife 5, e13325, 10.7554/eLife.13325.

Leyser O. 2018. Auxin signaling. Plant Physiology 176, 465–479, 10.1104/pp.17.00765.

Lin Q, Wang J, Gong J, Meng ZZ, Jin Y, Zhang L, Zhang Z, Sun J, Kai L, Qi S. 2024. Tomato SlARF5 participate in the flower organ initiation process and control plant height. BMC Plant Biology 24, 993, 10.1186/s12870-024-05707-z.

Liscum E, Reed JW. 2002. Genetics of Aux/IAA and ARF action in plant growth and development. Plant Molecular Biology 49, 387–400, https://doi.org/A:1015255030047/10.1023.

Liu M, Chen Y, Chen Y, Shin JH, Mila I, Audran C, Zouine M, Pirrello J, Bouzayen M. 2018. The tomato Ethylene Response Factor Sl-ERF.B3 integrates ethylene and auxin signaling via direct regulation of Sl-Aux/IAA27. New Phytologist 219, 631–640, 10.1111/nph.15165.

Lu X, Wu J, Shi QQ, Sun S, Cheng Y, Zhou G, Li R, Wang H, van der Knaap E, Cui X. 2025. A feedback loop at the THERMOSENSITIVE PARTHENOCARPY 4 locus controls tomato fruit set under heat stress. Nature Communications 16, 4184, 10.1038/s41467-025-59522-7.

Madrigal P, Thanki AS, Fexova S, et al. 2026. Expression Atlas in 2026: enabling FAIR and open expression data through community collaboration and integration. Nucleic Acids Research 54, D147–D157, 10.1093/nar/gkaf1238.

Man N, Teboul N, Bahu A, Friesch M, Israeli A, Arazi T, Hause B, Ori N. 2026. The miR167–ARF8 module coordinates stamen–pistil development and fruit set in tomato. New Phytologist 252, 647–665, https://doi.org/nph.71503/10.1111.

Martinez CC, Li S, Woodhouse MR, Sugimoto K, Sinha NR. 2021. Spatial transcriptional signatures define margin morphogenesis along the proximal–distal and medio-lateral axes in tomato (Solanum lycopersicum) leaves. Plant Cell 33, 44–65, 10.1093/plcell/koaa012.

Mazzucato A, Cellini F, Bouzayen M, Zouine M, Mila I, Minoia S, Petrozza A, Picarella ME, Ruiu F, Carriero F. 2015. A TILLING allele of the tomato Aux/IAA9 gene offers new insights into fruit set mechanisms and perspectives for breeding seedless tomatoes. Molecular Breeding 35, 22, 10.1007/s11032-015-0222-8.

McCormick S. 1991. Transformation of tomato with Agrobacterium tumefaciens. In: Keith Lindsey, ed. Plant Tissue Culture Manual: Fundamentals and Applications. Dordrecht: Kluwer Academic Publishers, 1–9.

Morffy N, Strader LC. 2022. Structural Aspects of Auxin Signaling. Cold Spring Harbor Perspectives in Biology 14, a039883, 10.1101/cshperspect.a039883.

Moubayidin L, Østergaard L. 2014. Dynamic control of auxin distribution imposes a bilateral-to-radial symmetry switch during gynoecium development. Current Biology 24, 2743–2748, 10.1016/j.cub.2014.09.080.

Mubarok S, Jadid N, Widiastuti A, Derajat Matra D, Budiarto R, Lestari FW, Nuraini A, Suminar E, Pradana Nur Rahmat B, Ezura H. 2023. Parthenocarpic tomato mutants, iaa9-3 and iaa9-5, show plant adaptability and fruiting ability under heat-stress conditions. Frontiers in Plant Science 14, 1090774, 10.3389/fpls.2023.1090774.

Nagpal P, Walker LM, Young JC, Sonawala A, Timpte C, Estelle M, Reed JW. 2000. AXR2 Encodes a Member of the Aux/IAA Protein Family. Plant Physiology 123, 563–573, 10.1104/pp.123.2.563.

Nanao MH, Vinos-Poyo T, Brunoud G, et al. 2014. Structural basis for oligomerization of auxin transcriptional regulators. Nature Communications 5, 3617, 10.1038/ncomms4617.

Nemhauser JL, Feldman LJ, Zambryski PC. 2000. Auxin and ETTIN in Arabidopsis gynoecium morphogenesis. Development 127, 3877–3888, 10.1242/dev.127.18.3877.

Nguyen CC, Van Vu T, Shelake RM, Nguyen NT, Khanh TD, Kim WY, Kim JY. 2024. Generation of parthenocarpic tomato plants in multiple elite cultivars using the CRISPR/Cas9 system. Molecular Breeding 44, 13, 10.1007/s11032-024-01452-1.

Ni J, Zhu Z, Wang G, Shen Y, Zhang Y, Wu P. 2014. Intragenic suppressor of Osiaa23 revealed a conserved Tryptophan residue crucial for protein-protein interactions. PLoS ONE 9, e85358, 10.1371/journal.pone.0085358.

Okushima Y, Overvoorde PJ, Arima K, et al. 2005. Functional genomic analysis of the AUXIN RESPONSE FACTOR gene family members in Arabidopsis thaliana: Unique and overlapping functions of ARF7 and ARF19. Plant Cell 17, 444–463, 10.1105/tpc.104.028316.

Ori N. 2019. Dissecting the biological functions of ARF and aux/IAA genes. Plant Cell 31, 1210–1211, 10.1105/tpc.19.00330.

Ouellet F, Overvoorde PJ, Theologis A. 2001. IAA17/AXR3: Biochemical Insight into an Auxin Mutant Phenotype. The Plant Cell 13, 829–841, https://doi.org/tpc.13.4.829/10.1105.

Overvoorde PJ, Okushima Y, Alonso JM, et al. 2005. Functional genomic analysis of the AUXIN/INDOLE-3-ACETIC ACID gene family members in Arabidopsis thaliana. Plant Cell 17, 3282–3300, 10.1105/tpc.105.036723.

Pattison RJ, Csukasi F, Zheng Y, Fei Z, van der Knaap E, Catalá C. 2015. Comprehensive tissue-specific transcriptome analysis reveals distinct regulatory programs during early tomato fruit development. Plant Physiology 168, 1684–1701, 10.1104/pp.15.00287.

Prigge MJ, Platre M, Kadakia N, et al. 2020. Genetic analysis of the Arabidopsis TIR1/AFB auxin receptors reveals both overlapping and specialized functions. eLife 9, e54740, https://doi.org/eLife.54740/10.7554.

Reed JW. 2001. Roles and activities of Aux/IAA proteins in Arabidopsis. Trends in Plant Science 6, 420–425, https://doi.org/S1360-1385(01)02042-8/10.1016.

Rouse D, Mackay P, Stirnberg P, Estelle M, Leyser O. 1998. Changes in Auxin Response from Mutations in an AUX/IAA Gene. Science 279, 1371–1373, https://doi.org/science.279.5355.1371/10.1126.

Saito T, Ariizumi T, Okabe Y, Asamizu E, Hiwasa-Tanase K, Fukuda N, Mizoguchi T, Yamazaki Y, Aoki K, Ezura H. 2011. TOMATOMA: A novel tomato mutant database distributing micro-tom mutant collections. Plant and Cell Physiology 52, 283–296, 10.1093/pcp/pcr004.

Salehin M, Li B, Tang M, Katz E, Song L, Ecker JR, Kliebenstein DJ, Estelle M. 2019. Auxin-sensitive Aux/IAA proteins mediate drought tolerance in Arabidopsis by regulating glucosinolate levels. Nature Communications 10, 4021, 10.1038/s41467-019-12002-1.

Sato S, Tabata S, Hirakawa H, et al. 2012. The tomato genome sequence provides insights into fleshy fruit evolution. Nature 485, 635–641, 10.1038/nature11119.

Shani E, Ben-Gera H, Shleizer-Burko S, Burko Y, Weiss D, Ori N. 2010. Cytokinin regulates compound leaf development in tomato c w. Plant Cell 22, 3206–3217, 10.1105/tpc.110.078253.

Shani E, Salehin M, Zhang Y, et al. 2017. Plant Stress Tolerance Requires Auxin-Sensitive Aux/IAA Transcriptional Repressors. Current Biology 27, 437–444, 10.1016/j.cub.2016.12.016.

Su LY, Audran C, Bouzayen M, Roustan JP, Chervin C. 2015. The Aux/IAA, Sl-IAA17 regulates quality parameters over tomato fruit development. Plant Signaling and Behavior 10, e1071001, 10.1080/15592324.2015.1071001.

Su L, Bassa C, Audran C, Mila I, Cheniclet C, Chevalier C, Bouzayen M, Roustan JP, Chervin C. 2014. The auxin Sl-IAA17 transcriptional repressor controls fruit size via the regulation of endoreduplication-related cell expansion. Plant and Cell Physiology 55, 1969–1976, 10.1093/pcp/pcu124.

Su L, Zhang T, Yang B, Dong T, Liu X, Bai Y, Liu H, Xiong J, Zhong Y, Cheng ZM (Max). 2023. Different evolutionary patterns of TIR1/AFBs and AUX/IAAs and their implications for the morphogenesis of land plants. BMC Plant Biology 23, 265, 10.1186/s12870-023-04253-4.

Tamura K, Stecher G, Kumar S. 2021. MEGA11: Molecular Evolutionary Genetics Analysis Version 11. Molecular Biology and Evolution 38, 3022–3027, 10.1093/molbev/msab120.

Tian Q, Reed JW. 1999. Control of auxin-regulated root development by the Arabidopsis thaliana SHY2/IAA3gene. Development 126, 711–721, https://doi.org/dev.126.4.711/10.1242.

Tiwari SB, Hagen G, Guilfoyle TJ. 2004. Aux/IAA Proteins Contain a Potent Transcriptional Repression Domain. Plant Cell 16, 533–543, 10.1105/tpc.017384.

Tiwari SB, Wang XJ, Hagen G, Guilfoyle TJ. 2001. Aux/IAA proteins are active repressors, and their stability and activity are modulated by auxin. Plant Cell 13, 2809–2822, 10.1105/tpc.13.12.2809.

Ueta R, Abe C, Watanabe T, Sugano SS, Ishihara R, Ezura H, Osakabe Y, Osakabe K. 2017. Rapid breeding of parthenocarpic tomato plants using CRISPR/Cas9. Scientific Reports 7, 1–8, 10.1038/s41598-017-00501-4.

Wang Y, Clevenger JP, Illa-Berenguer E, Meulia T, Van Der Knaap E, Sun L. 2019. A Comparison of sun, ovate, fs8.1 and Auxin Application on Tomato Fruit Shape and Gene Expression. Plant and Cell Physiology 60, 1067–1081, 10.1093/pcp/pcz024.

Wang H, Jones B, Li Z, Frasse P, Delalande C, Regad F, Chaabouni S, Latché A, Pech JC, Bouzayen M. 2005. The tomato Aux/IAA transcription factor IAA9 is involved in fruit development and leaf morphogenesis. Plant Cell 17, 2676–2692, 10.1105/tpc.105.033415.

Wang D, Pei K, Fu Y, Sun Z, Li S, Liu H, Tang K, Han B, Tao Y. 2007. Genome-wide analysis of the auxin response factors (ARF) gene family in rice (Oryza sativa). Gene 394, 13–24, 10.1016/j.gene.2007.01.006.

Wang H, Schauer N, Usadel B, Frasse P, Zouine M, Hernould M, Latché A, Pech JC, Fernie AR, Bouzayena M. 2009. Regulatory features underlying pollination-dependent and-independent tomato fruit set revealed by transcript and primary metabolite profiling. Plant Cell 21, 1428–1452, 10.1105/tpc.108.060830.

Wang B, Smith SM, Li J. 2018. Genetic Regulation of Shoot Architecture. Annual Review of Plant Biology 12, 437–468, 10.1146/annurev-arplant-042817.

Weber E, Gruetzner R, Werner S, Engler C, Marillonnet S. 2011. Assembly of designer tal effectors by golden gate cloning. PLoS ONE 6, e19722, 10.1371/journal.pone.0019722.

Weijers D, Wagner D. 2016. Transcriptional Responses to the Auxin Hormone. Annual Review of Plant Biology 67, 539–574, 10.1146/annurev-arplant-043015-112122.

Wen Q, Gong Q, Yu H, Yang P. 2025. Aux/IAAs: specificity and redundancy. Plant Signaling and Behavior 20, 2530541, 10.1080/15592324.2025.2530541.

Wu J, Peng Z, Liu S, He Y, Cheng L, Kong F, Wang J, Lu G. 2012. Genome-wide analysis of Aux/IAA gene family in Solanaceae species using tomato as a model. Molecular Genetics and Genomics 287, 295–311, 10.1007/s00438-012-0675-y.

Yang X, Ma Y, Chen J, Huang M, Qi M, Han N, Bian H, Qiu T, Yan Q, Wang J. 2024. Sextuple knockouts of a highly conserved and coexpressed AUXIN/INDOLE-3-ACETIC ACID gene set confer shade avoidance-like responses in Arabidopsis. Plant Cell and Environment 47, 4483–4497, 10.1111/pce.15039.

Zhang J, Chen R, Xiao J, Qian C, Wang T, Li H, Ouyang B, Ye Z. 2007. A single-base deletion mutation in SlIAA9 gene causes tomato (Solanum lycopersicum) entire mutant. Journal of Plant Research 120, 671–678, 10.1007/s10265-007-0109-9.

Zhao Y, Yu Z, Shi J, Li H, Zhang Z, Dai H. 2026. The FaIAA27-FaARF9 Complex Regulates Anthocyanin Biosynthesis in Cultivated Strawberries by Increasing the Transcriptional Repression of FaERF4 on FaMYB5. Plant, Cell and Environment 10.1111/pce.71067.

Zheng Q, Takei-Hoshi R, Okumura H, Ito M, Kawaguchi K, Otagaki S, Matsumoto S, Luo Z, Zhang Q, Shiratake K. 2022. Genome editing of SlMYB3R3, a cell cycle transcription factor gene of tomato, induces elongated fruit shape. Journal of Experimental Botany 73, 7312–7325, 10.1093/jxb/erac352.

